# Diagnostic performance and exploratory longitudinal applications of a patient-side faecal calprotectin lateral flow test in dogs and cats

**DOI:** 10.64898/2026.12.27.776957

**Authors:** Helen Howshall, Christina Maunder, Lucy Williams, Rajesh Odedra, Tristan Cogan

**Affiliations:** Bristol Veterinary School, University of Bristol, Bristol, United Kingdom; Langford Vets, Bristol, UK; Carus Animal Health Ltd, Sycamore House, Stevenage, United Kingdom

**Keywords:** Faecal calprotectin, chronic enteropathy, dogs, cats, lateral flow test, food-responsive enteropathy, diagnostic accuracy, intestinal inflammation

## Abstract

Faecal calprotectin is a potential biomarker of intestinal inflammation in dogs and cats, although laboratory-based methods may limit its accessibility in routine clinical practice. This study evaluated the diagnostic performance of a novel patient-side faecal calprotectin lateral flow test (LFT; GIQuest^®^) using visual interpretation, compared with quantitative Axxin reader analysis and laboratory-based enzyme-linked immunosorbent assay (ELISA). Faecal samples were obtained from 50 healthy dogs, 50 dogs with histopathologically confirmed chronic inflammatory enteropathy (CIE), 50 healthy cats and 50 cats with clinically diagnosed chronic enteropathy (CE). Additional exploratory canine cohorts included dogs with intestinal carcinoma (n = 20), dogs receiving non-steroidal anti-inflammatory drugs (NSAIDs; n = 20) and dogs with food-responsive enteropathy (FRE; n = 20) undergoing dietary intervention. Diagnostic performance was assessed using receiver operating characteristic (ROC) analysis, while longitudinal changes in visual LFT scores were evaluated in the NSAID and FRE cohorts. Visual LFT interpretation demonstrated excellent discrimination between healthy and affected animals, with areas under the curve of 0.988 in dogs and 0.990 in cats, comparable to Axxin reader analysis (0.987 and 0.998, respectively) and ELISA (0.987 and 0.995, respectively). In dogs, thresholds of ≥2 and ≥3 produced equivalent maximum Youden’s J values, with sensitivity and specificity of 100% and 90% at ≥2, and 94% and 96% at ≥3, respectively. In cats, at the selected positivity threshold of ≥2, sensitivity and specificity were 92% and 100%, respectively. All 20 dogs with intestinal carcinoma had LFT scores ≥2, demonstrating that elevated LFT scores were not specific to CIE. Following 14 days of NSAID administration, LFT scores increased in 13 of 20 dogs, while all 20 dogs with FRE demonstrated reductions following 12 weeks of dietary intervention, with eight falling below the borderline range. These findings demonstrate that visual interpretation of a patient-side faecal calprotectin LFT can achieve high diagnostic discrimination without dedicated reading equipment. The consistent reductions observed during dietary management support further investigation of the assay for longitudinal assessment alongside clinical evaluation.

## Introduction

Chronic inflammatory enteropathies (CIE) are a common cause of persistent gastrointestinal disease in dogs and cats and encompass a group of disorders characterised by chronic gastrointestinal signs (present for at least 3 weeks) and intestinal mucosal inflammation (1, 2). Diagnosis is based on integration of clinical findings, exclusion of other causes of chronic gastrointestinal disease and, where available and appropriate, histopathological evaluation of gastrointestinal biopsy samples (1). However, objective assessment of intestinal inflammatory activity remains challenging, particularly when monitoring disease progression and response to treatment (3). Many clients may be unable to access endoscopy for their pets due to financial constraints, lack of equipment or operator expertise or comorbidities increasing the risk of general anaesthesia. The identification of reliable, non-invasive biomarkers of intestinal inflammation has therefore become an important area of investigation in both human and veterinary medicine (3).

Calprotectin is a calcium and zinc-binding protein complex belonging to the S100 family of proteins. It is abundantly expressed within neutrophils and, to a lesser extent, monocytes and activated macrophages. During intestinal inflammation, migration and activation of inflammatory cells within the gastrointestinal mucosa results in release of calprotectin into the intestinal lumen, where it can subsequently be measured in faeces (4–6). In human medicine, faecal calprotectin is widely used as a marker of intestinal inflammation and has established applications in the diagnosis and monitoring of inflammatory bowel disease (5, 7, 8).

Interest in the veterinary applications of faecal calprotectin has increased over the past decade (9). Studies in dogs have demonstrated significantly increased faecal calprotectin concentrations in animals with chronic enteropathies compared with healthy controls, and associations have been reported between faecal calprotectin concentrations and histopathological severity of intestinal inflammation (2, 10, 11). While evidence supporting the use of faecal calprotectin in dogs continues to grow, the feline evidence base remains comparatively limited. Recent studies have demonstrated increased faecal calprotectin concentrations in cats with chronic enteropathy and reductions following successful treatment (12, 13). Together, these findings support further investigation of faecal calprotectin as a biomarker in dogs and cats, including the development of testing methods suitable for routine clinical practice.

Faecal calprotectin is conventionally measured using laboratory-based assays, including enzyme-linked immunosorbent assays (ELISAs). Although these methods allow quantitative measurement, the need for sample submission and laboratory analysis may limit their immediate application in clinical practice. A relatively inexpensive patient-side test would provide immediate results, without specialist equipment and could make faecal calprotectin assessment more accessible to first-opinion practitioners. However, the diagnostic discrimination achieved using visual interpretation, and its performance relative to instrument-based reading and laboratory ELISA measurement, must first be evaluated.

Whilst such a test could have considerable clinical value in the assessment of dogs with chronic inflammatory enteropathy (CIE) and cats with chronic enteropathy (CE), it is necessary to understand how faecal calprotectin behaves in other gastrointestinal conditions and in response to clinical intervention. Calprotectin is a marker of intestinal inflammation rather than a disease-specific biomarker, and increased faecal concentrations have been reported in a variety of conditions associated with gastrointestinal inflammation or mucosal injury, including intestinal neoplasia and chronic enteropathies (11, 13). Evaluating LFT results in animals with intestinal carcinoma may therefore help define the interpretation of an increased result and determine whether increased scores are specific to CIE. Similarly, assessing changes following NSAID administration provides an opportunity to explore the response of the assay to another potential cause of intestinal inflammatory activity or mucosal injury. In addition to its potential role in initial assessment, faecal calprotectin measurement may be useful for monitoring changes in intestinal inflammatory activity over time. Assessing whether LFT scores change following dietary intervention in animals with food-responsive enteropathy (FRE) may therefore provide insight into the potential utility of the assay for longitudinal assessment.

The primary objective of this study was to evaluate the ability of a novel patient-side faecal calprotectin assay (GIQuest®) to discriminate between dogs with chronic inflammatory enteropathy (CIE) and healthy controls using visual interpretation of lateral flow test (LFT) scores, and to compare its performance with instrument-based reading (Axxin reader) and laboratory-based enzyme-linked immunosorbent assay (ELISA) measurement. A secondary objective was to evaluate the ability of the assay to differentiate cats with clinically diagnosed chronic enteropathy (CE) from healthy controls and again compare this to corresponding Axxin reader and ELISA measurements. Although the assay was developed using a canine-specific antibody, reported cross-reactivity of canine and feline calprotectin provided the rationale for investigation of its use in feline samples (14). Additional exploratory objectives were to evaluate LFT scores in dogs with intestinal carcinoma and to assess changes in LFT scores associated with short-term non-steroidal anti-inflammatory drug (NSAID) administration and dietary management of food responsive enteropathy (FRE).

## Materials and Methods

### Study design and recruitment

This prospective diagnostic study evaluated a lateral flow test (LFT) for faecal calprotectin detection in dogs and cats. Dogs and cats were recruited from clinical cases and healthy controls from UK referral hospitals between February 2021 and June 2025. Animals were enrolled as a convenience sample based on eligibility and owner consent. Ethical approval was obtained from the University of Bristol Animal Welfare and Ethical Review Body (AWERB; approval reference 20-060), and written informed owner consent was obtained prior to enrolment.

The primary diagnostic accuracy analyses compared healthy dogs with dogs diagnosed with chronic inflammatory enteropathy (CIE), and healthy cats with cats diagnosed with chronic enteropathy (CE). Additional canine cohorts were included to explore LFT results in intestinal carcinoma and changes in LFT scores following NSAID administration and dietary intervention.

### Clinical Groups Canine subjects

Five canine groups were recruited:

1. **Healthy controls (n = 50):** Dogs with no prior history of gastrointestinal disease, no evidence of acute gastrointestinal disturbance within the preceding 30 days, no current or recent antibiotic, corticosteroid or other anti-inflammatory treatment, and not maintained on specialised or exclusion diets.
2. **Chronic inflammatory enteropathy (CIE; n = 50):** As per the ACVIM-endorsed consensus statement, the diagnosis of CIE was made by endoscopy with histopathology (1). Dogs presenting with chronic diarrhoea underwent diagnostic endoscopy, and mucosal biopsies were obtained having excluded extra-gastrointestinal and infectious causes with clinicopathological testing and diagnostic imaging. Histopathological evaluation confirmed chronic inflammatory enteropathy.
3. **Intestinal carcinoma (n = 20):** An additional 20 dogs with chronic diarrhoea were noted to have pathological changes suggestive of neoplasia, and histopathological examination confirmed carcinoma.
4. **Non-Steroidal Anti-Inflammatory Drugs (NSAIDs) Group (n=20):** Dogs without any diagnosed GI pathology that were prescribed non-steroidal anti-inflammatory drugs (NSAIDs) as part of unrelated clinical management. Faecal samples were obtained immediately prior to initiation of NSAID therapy and again after 14 days of treatment, for comparative quantification of calprotectin levels to assess changes in faecal calprotectin-associated LFT scores following NSAID administration.
5. **Food-Responsive Enteropathy (FRE) Group (n=20):** As per the ACVIM-endorsed consensus statement (1), these dogs were diagnosed with FRE based upon their positive clinical response to an elimination diet. Only dogs demonstrating a positive clinical response to dietary intervention and with paired pre- and post-intervention faecal samples were included in this exploratory analysis. Faecal samples were collected before dietary intervention and after 12 weeks of dietary therapy to evaluate longitudinal changes in LFT score.

### Feline Subjects

Two feline groups were recruited:

1. **Healthy Controls (n=50):** Cats with no prior history of gastrointestinal disease, no evidence of acute gastrointestinal disturbance within the preceding 30 days, no current or recent antibiotic, corticosteroid or other anti-inflammatory treatment, and not maintained on specialised or exclusion diets.
2. **Chronic Enteropathy (CE) Group (n=50):** As per previous studies investigating faecal calprotectin concentration (13, 15) cats were included in the study if they had a thorough patient history and physical examination performed, gastrointestinal signs for > 3 weeks and extra-gastrointestinal or infectious causes had been excluded with clinicopathological testing and diagnostic imaging.

Histopathological confirmation was not required for inclusion, as the feline cohort was defined according to clinical criteria for chronic enteropathy rather than a specific histopathological diagnosis (16).

### Sample processing

Faecal samples from these clinical groups were processed using the Smart Extractor (Carus Animal Health) according to manufacturer protocol. Homogenised extracts were applied to the LFT, with line intensity assessed visually via a 0-10 reference scale and quantitatively using an Axxin reader (Axxin Pty Ltd). In parallel, canine and feline calprotectin concentrations were measured by using a laboratory-based ELISA (Cusabio), which served as the laboratory comparator method for faecal calprotectin measurement.

### Index Test: Lateral Flow Test (LFT)

Lateral flow testing was performed using the GIQuest® LFT (Carus Animal Health), incorporating monoclonal antibodies raised against recombinant canine calprotectin. Test line intensity was scored visually using a 0-10 reference card and in parallel using an Axxin lateral flow reader (Axxin Pty Ltd, Australia). Quantitative readings were reported as area under the optical density peak (“Area”). LFT interpretation (both visual and Axxin) was performed without knowledge of the clinical information or the corresponding ELISA-measured faecal calprotectin concentrations. Visual scores were assigned by a single trained investigator using the reference card at the manufacturer’s specified read time.

A standard calibration curve was generated using recombinant calprotectin (0.75–100 mg/kg) in five replicates. A 4-parameter logistic (4PL) curve was fitted to estimate calprotectin concentration from signal intensity. The fitted calibration curve was subsequently used to establish the relationship between visual LFT scores (0–10) and estimated calprotectin concentrations, as presented in Table 1.

**Table 1.** Relationship between visual lateral flow test (LFT) score and corresponding faecal calprotectin concentration (mg/kg), derived from the fitted four-parameter logistic (4PL) calibration curve.

| **Visual LFT score (0-10)** | **Calprotectin level (mg/kg)** |
|---|---|
| **0** | 0 |
| **1** | 2 |
| **2** | 2.5 |
| **3** | 3 |
| **4** | 3.75 |
| **5** | 4.5 |
| **6** | 5.6 |
| **7** | 6.5 |
| **8** | 7.7 |
| **9** | 12.8 |
| **10** | >16 |

### Laboratory Comparator Assay: Enzyme-Linked Immunosorbent Assay (ELISA)

Faecal calprotectin was quantified using a research-grade ELISA (Cusabio), following manufacturer instructions, which was used as the laboratory comparator method for faecal calprotectin measurement. Samples were weighed, homogenised in extraction buffer, and processed according to the kit protocol with provided feline or canine standards used as controls. Assays were performed in triplicate. ELISA interpretation was performed without knowledge of the clinical group classification. No results were outside of the assay’s analytical range.

### Statistical Analysis

Data were analysed using R (v4.3). Receiver operating characteristic (ROC) analysis was used to evaluate diagnostic performance, with optimal thresholds determined post hoc using Youden’s J statistic. Sensitivity, specificity and area under the curve (AUC) were calculated with 95% confidence intervals; DeLong’s method was used for AUC confidence intervals. Spearman’s rank correlation assessed associations between measurement methods. Paired changes in LFT scores following NSAID administration and dietary intervention were analysed using two-sided exact sign tests. The exploratory carcinoma cohort was assessed descriptively.

## Results

Lateral flow test performance was evaluated in a cohort of 100 dogs and 100 cats, each comprising 50 healthy controls and 50 animals with chronic inflammatory enteropathy or feline chronic enteropathy, respectively. The diagnostic discrimination of the visual LFT was evaluated against the predefined clinical group classifications and compared with that of quantitative Axxin reader analysis and laboratory ELISA measurement. An additional 60 dogs were included in exploratory groups comprising dogs with intestinal carcinoma (n = 20), dogs receiving non-steroidal anti-inflammatory drugs (NSAIDs; n = 20) and dogs with food-responsive enteropathy (FRE; n = 20). LFT scores were assessed in the carcinoma group, while paired LFT measurements were obtained before and after NSAID administration or dietary intervention in the respective treatment groups.

### Diagnostic Performance in Dogs

LFT scores effectively distinguished between healthy dogs and those with histologically confirmed CIE. The distributions of visual LFT scores and estimated faecal calprotectin concentrations derived from Axxin reader measurements are shown in Figure 1.

**Figure 1.**
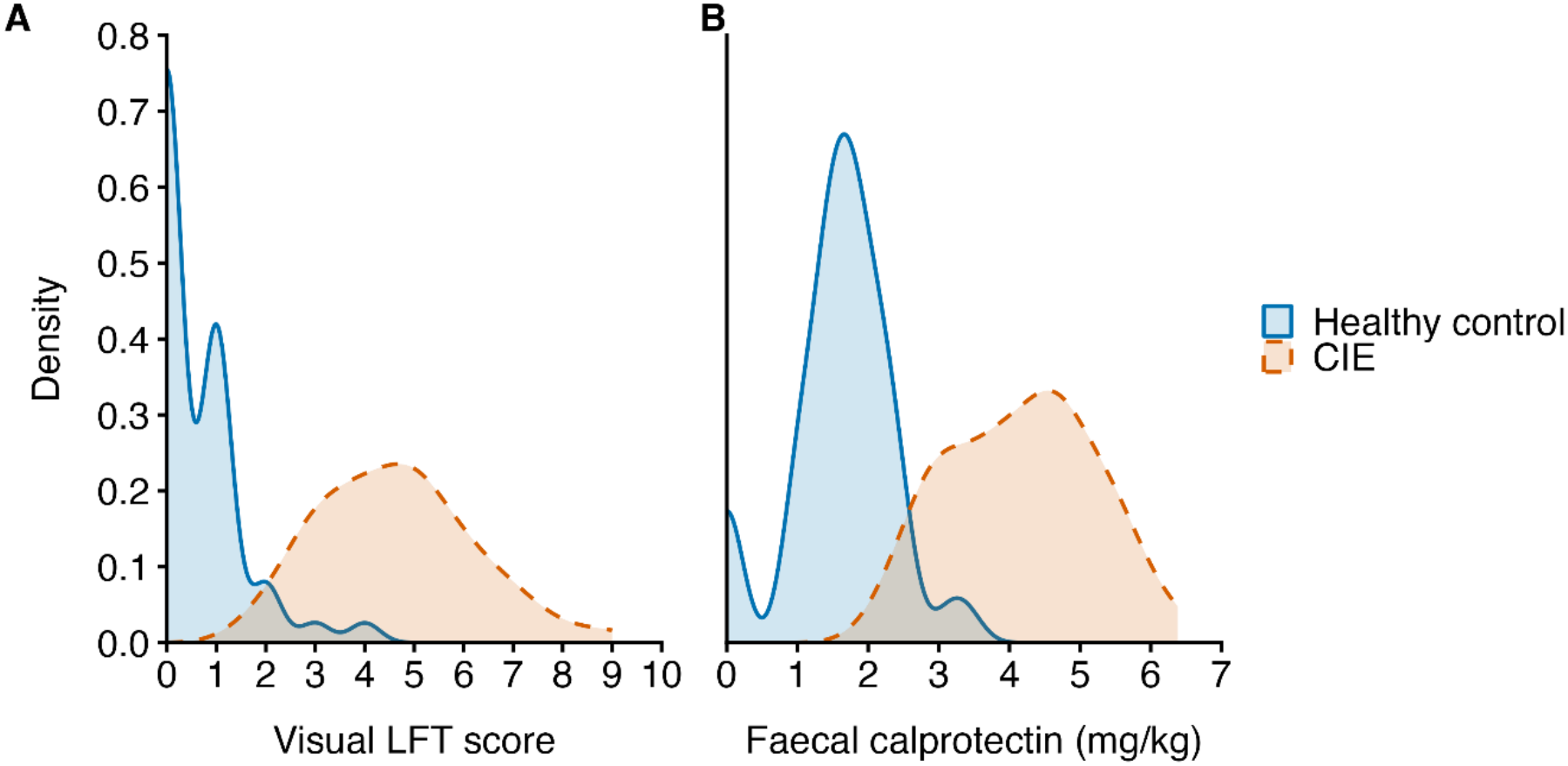
Density plots comparing healthy control dogs (solid blue line) and chronic inflammatory enteropathy (CIE; dashed orange line) for (A) visual lateral flow test (LFT) scores and (B) estimated faecal calprotectin concentrations derived from Axxin reader signal intensity.

Optimal thresholds were determined using Youden’s J statistic. Two thresholds, ≥2 and ≥3, produced the same maximum Youden’s J of 0.90 and overall classification accuracy of 95%. At a threshold of ≥2, sensitivity was 100% and specificity was 90%, whereas at ≥3, sensitivity was 94% and specificity was 96%. Within the clinical interpretation of the assay, a score of 2 is classified as borderline rather than negative, while scores ≥3 are considered positive (Figure 2). Although both thresholds demonstrated equivalent overall classification performance, the ≥2 threshold maximised sensitivity and may therefore be clinically valuable where minimising the risk of missing dogs with CIE is prioritised. Conversely, the ≥3 threshold provided greater specificity, illustrating the trade-off between sensitivity and specificity depending on the intended clinical application.

**Figure 2.**
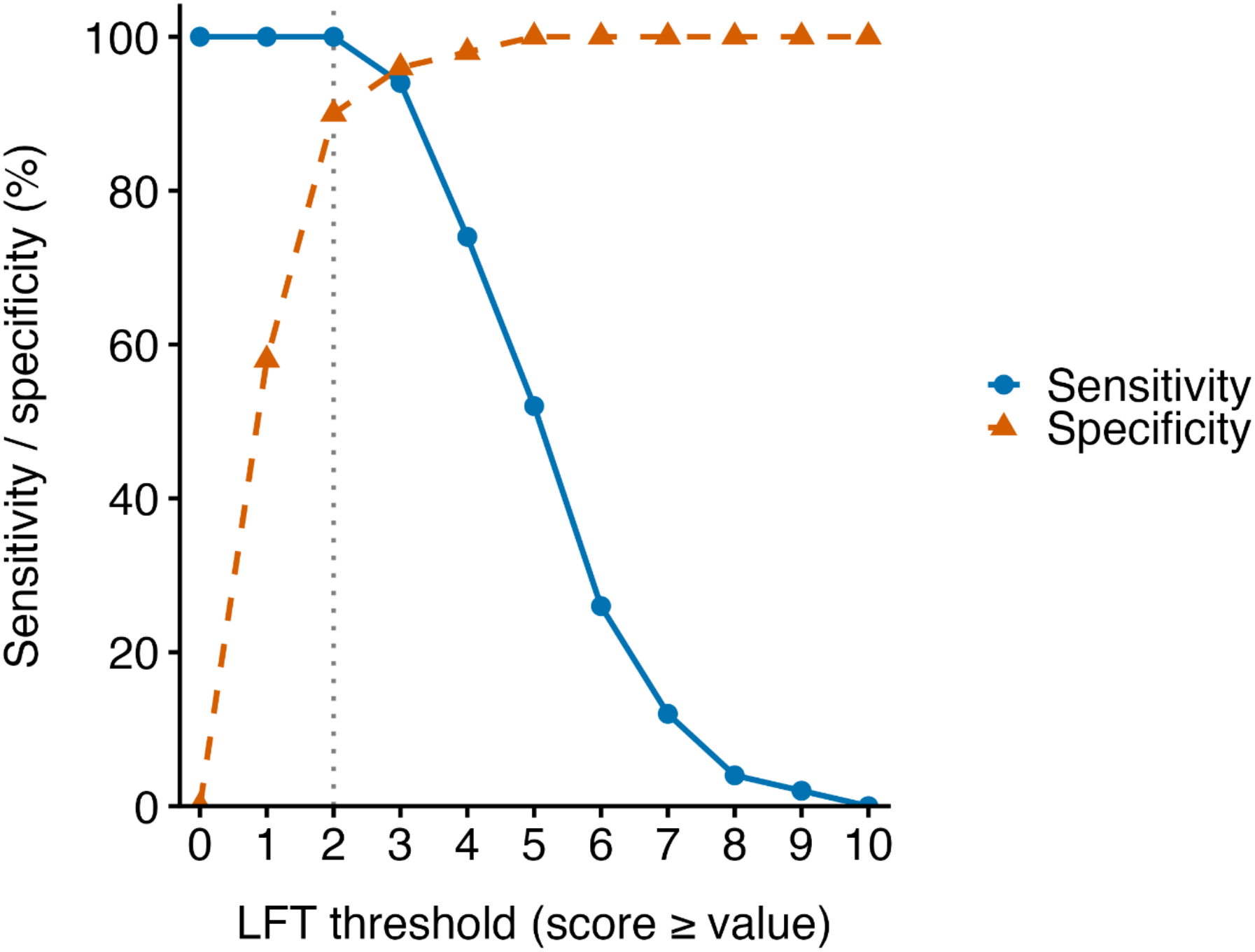
Sensitivity (blue solid line, circles) and specificity (orange dashed line, triangles) of the visual LFT across canine score thresholds. Thresholds of ≥2 and ≥3 both achieved the maximum Youden’s J statistic (0.90). A visual score of 2 is classified as borderline within the clinical interpretation of the assay, with scores ≥3 considered positive.

All three methods demonstrated high discrimination between healthy control dogs and dogs with confirmed CIE (Table 2), with AUC values of 0.988 (95% CI 0.971 to 1.000) for the LFT, 0.987 (95% CI 0.972 to 1.000) for the Axxin reader signal, and 0.987 (95% CI 0.971 to 1.000) for ELISA. Strong positive correlations were observed between LFT and ELISA measurements (Spearman’s ρ = 0.97, p < 2.2 × 10⁻¹⁶) and between LFT and Axxin reader measurements (ρ = 0.97, p < 2.2 × 10⁻¹⁶). Figure 3 shows the distribution of ELISA-measured faecal calprotectin concentrations in healthy control dogs and dogs with CIE.

**Figure 3.**
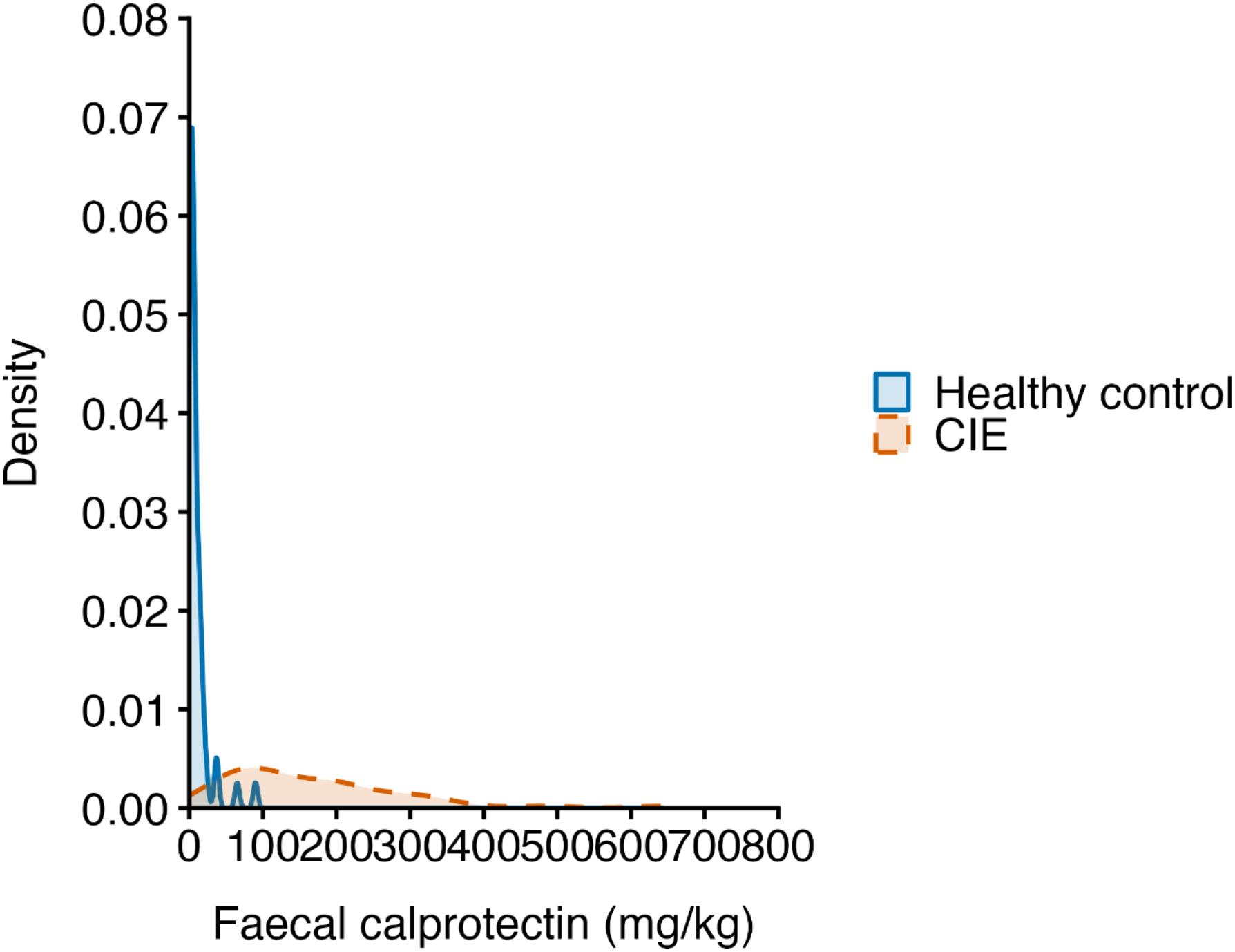
Density plot of faecal calprotectin concentrations measured by ELISA (laboratory comparator assay) in canine healthy control (blue solid line) and chronic inflammatory enteropathy (CIE; orange dashed line) groups.

**Table 2.** Summary of diagnostic performance metrics for three canine faecal calprotectin detection methods (LFT, Axxin reader, and ELISA), including AUC, sensitivity and specificity (with 95% confidence intervals), ROC-derived thresholds and Youden’s J. For the visual LFT, thresholds of ≥2 and ≥3 yielded the same maximum Youden’s J (0.90); the ≥2 threshold is presented, with a score of 2 classified as clinically borderline.

| **Marker** | **LFT** | **Axxin Reading** | **ELISA** |
|---|---|---|---|
| **AUC**<br>(95% CI) | **0.988**<br>(0.971–1.000) | **0.987**<br>(0.972–1.000) | **0.987**<br>(0.971–1.000) |
| **ROC-Derived Threshold** | **≥2** | **2355 (Area)** | **24 mg/kg** |
| **Sensitivity, %**<br>(95% CI) | **100**<br>(92.9–100) | **96**<br>(86.3–99.5) | **100**<br>(92.9–100) |
| **Specificity, %**<br>(95% CI) | **90**<br>(78.2–96.7) | **96**<br>(86.3–99.5) | **92**<br>(80.8–97.8) |
| **Youden’s J** | 0.9 | 0.92 | 0.92 |

Dogs with histopathologically confirmed intestinal carcinoma had LFT scores ≥2, corresponding to either borderline or positive results according to the clinical interpretation of the assay. The mean LFT score in this group was 4.7 (95% CI: 3.9–5.4), compared with 0.6 (95% CI: 0.3–0.8) in healthy controls. LFT scores in dogs with intestinal carcinoma overlapped substantially with those observed in dogs with CIE, with similar mean scores (4.7 vs 4.6), medians (5 in both groups), and score ranges (2–8 vs 2–9) (Figure 4).

**Figure 4.**
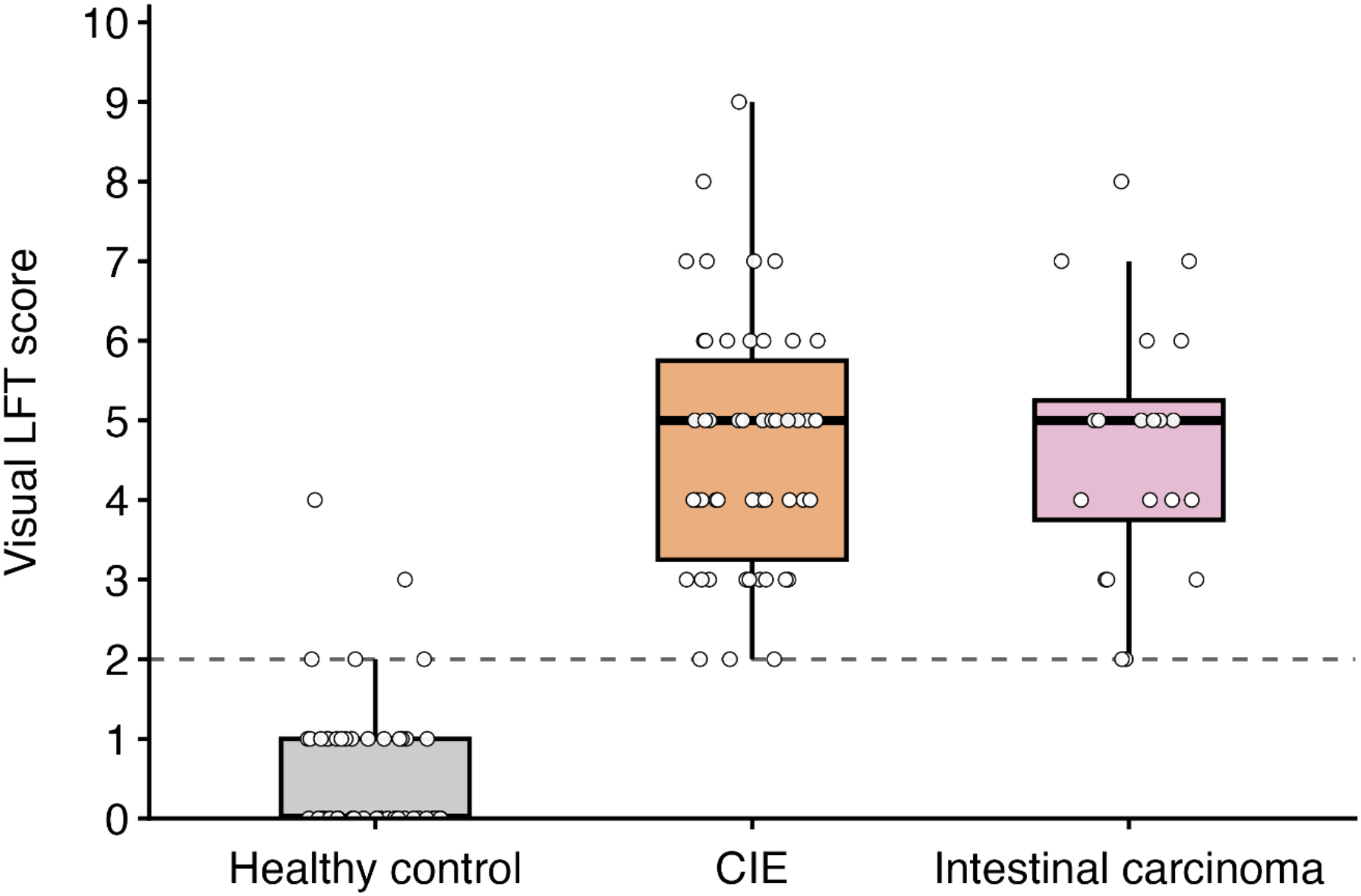
Box plot showing visual LFT scores in healthy control dogs (grey), dogs with chronic inflammatory enteropathy (CIE) (orange), and dogs with histopathologically confirmed intestinal carcinoma (pink). The dashed horizontal line indicates an LFT score of 2, classified as borderline within the clinical interpretation of the assay; scores ≥3 are considered positive.

In the NSAID group, LFT scores increased in 13/20 dogs, decreased in 2/20 and remained unchanged in 5/20 following 14 days of treatment (Figure 5). Before treatment, 2/20 dogs had LFT scores ≥2, compared with 8/20 following treatment. Mean LFT scores increased from 0.45 (95% CI: 0.15–0.75) to 1.5 (95% CI: 0.92–2.08). Median scores increased from 0 to 1, with a median paired change of 1. An exact paired sign test indicated that increases were more frequent than decreases (p = 0.0074).

**Figure 5.**
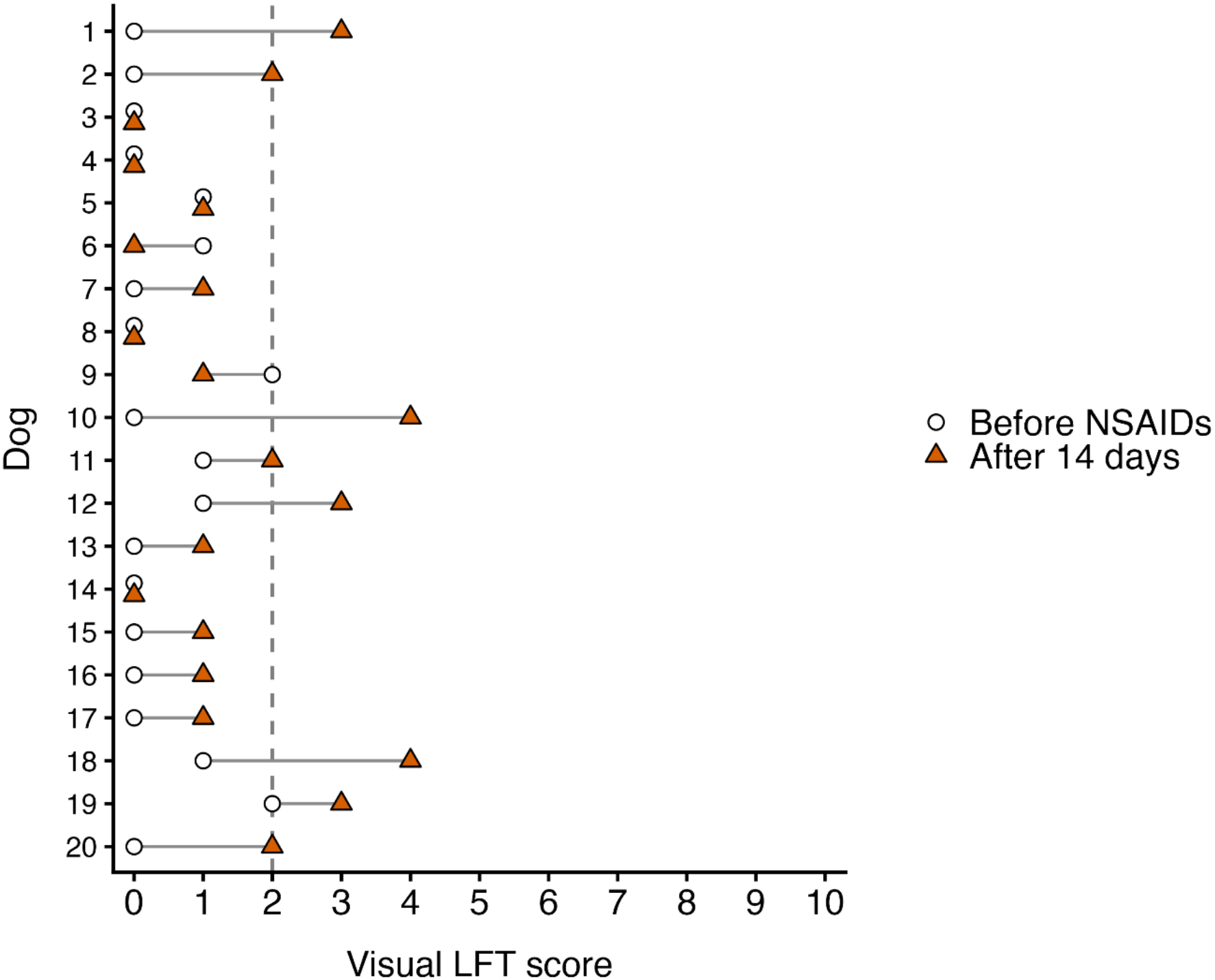
Dumbbell plot showing individual LFT scores in 20 dogs before and after 14 days of NSAID treatment. Connecting lines indicate paired measurements, and the dashed vertical line marks the borderline score of 2.

Dogs with FRE demonstrated significant reductions in LFT scores following 12 weeks of dietary intervention (Figure 6). All 20 dogs showed a reduction in their individual LFT scores (exact paired sign test, p < 0.001). All dogs had positive LFT results at baseline (scores ≥3; mean 4.7, 95% CI: 4.06–5.34), while post-diet scores dropped to a mean of 1.7 (95% CI: 1.13–2.27). Following dietary intervention, 8/20 dogs had negative-range scores of 0–1, while a further 7/20 had the borderline score of 2.

**Figure 6.**
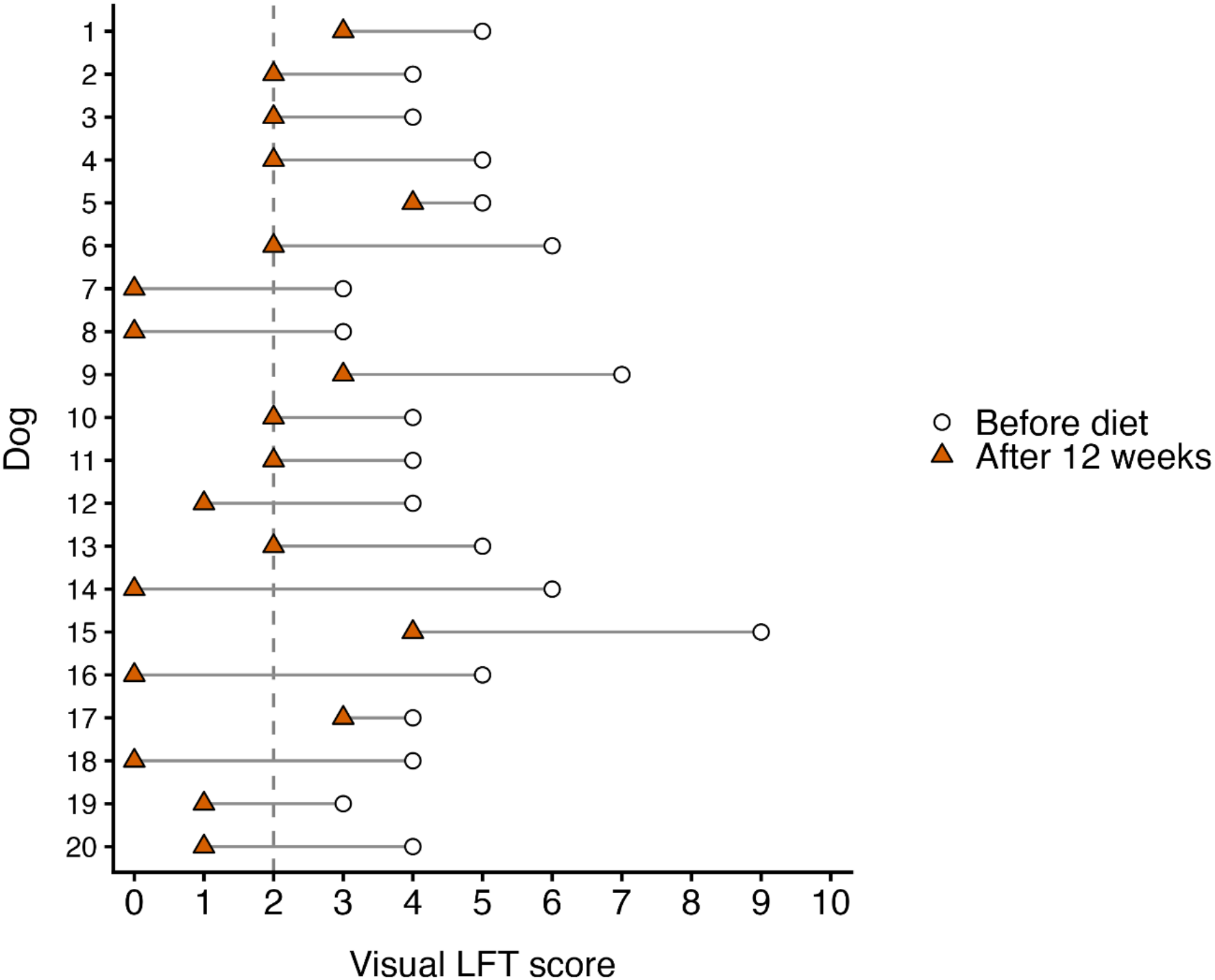
Dumbbell plot showing individual LFT scores in 20 dogs with food-responsive enteropathy (FRE) before and after 12 weeks of dietary intervention. Connecting lines indicate paired measurements, and the dashed vertical line marks the borderline score of 2.

### Diagnostic Performance in Cats

LFT scores effectively distinguished between healthy cats and those with clinically diagnosed chronic enteropathy (CE). Within the clinical interpretation of the assay, a visual LFT score of 1 is classified as borderline, while scores ≥2 are considered positive. At the selected positivity threshold of ≥2, 46/50 (92%) cats with CE tested positive, while the remaining four cats with CE had a borderline score of 1. All 50 healthy controls scored ≤1, including 12 cats with a borderline score of 1. Axxin-derived signal intensities showed a similar separation and were converted to estimated faecal calprotectin concentrations using a 4-parameter logistic (4PL) model (Figure 7).

**Figure 7.**
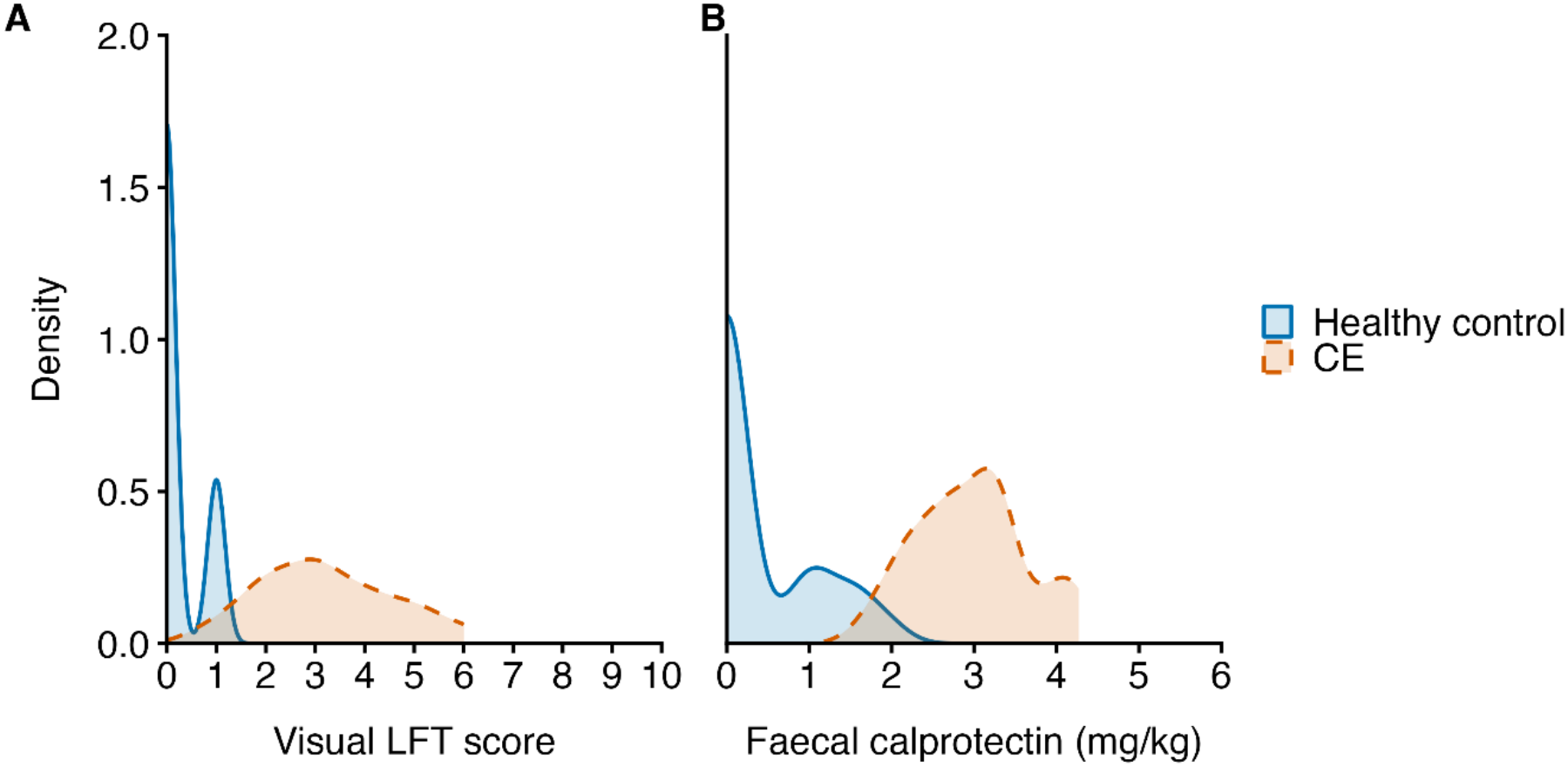
Density plots comparing healthy control cats (solid blue lines) and cats with chronic enteropathy (CE; orange dashed lines) for (A) visual lateral flow test (LFT) scores and (B) estimated faecal calprotectin concentrations (mg/kg) derived from Axxin reader measurements.

The optimal Youden’s J ROC-derived cut-off was 1.5, corresponding to a positivity threshold of ≥2 on the test’s integer visual scoring system. This is consistent with the clinical interpretation of the feline assay, in which a score of 1 is borderline and scores ≥2 are positive. At this threshold, the test achieved 92% sensitivity and 100% specificity (Figure 8). This gives an overall classification accuracy of 96% and corresponds to an estimated faecal calprotectin concentration of approximately 2.5 mg/kg, based on the assay calibration (Table 1).

**Figure 8.**
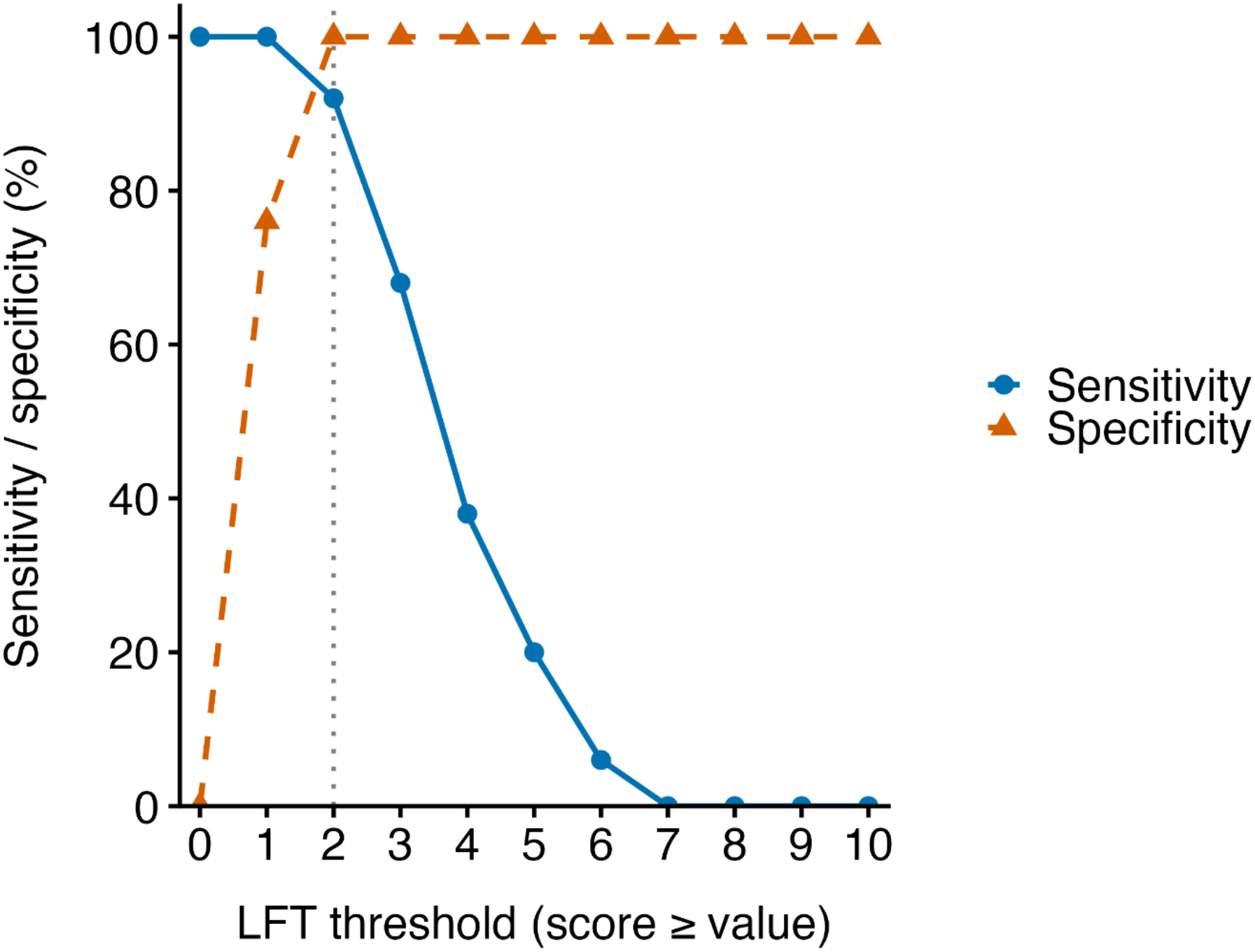
Sensitivity (blue solid line, circles) and specificity (orange dashed line, triangles) of the visual LFT across feline score thresholds. The dotted vertical line indicates the selected positivity threshold of ≥2, which maximised Youden’s J (0.92).

All three methods demonstrated excellent discrimination between healthy control cats and cats with clinically diagnosed CE (Table 3), with AUC values of 0.990 (95% CI 0.980 to 1.000) for the LFT, 0.998 (95% CI 0.994 to 1.000) for the Axxin reader signal, and 0.995 (95% CI 0.989 to 1.000) for ELISA. Strong correlations were observed between LFT and ELISA measurements (Spearman’s ρ = 0.96, *p* < 2.2 × 10⁻¹⁶) and between LFT and Axxin reader measurements (ρ = 0.96, *p* < 2.2 × 10⁻¹⁶). Figure 9 shows the distribution of ELISA-measured faecal calprotectin concentrations in healthy control cats and cats with clinically diagnosed CE.

**Figure 9.**
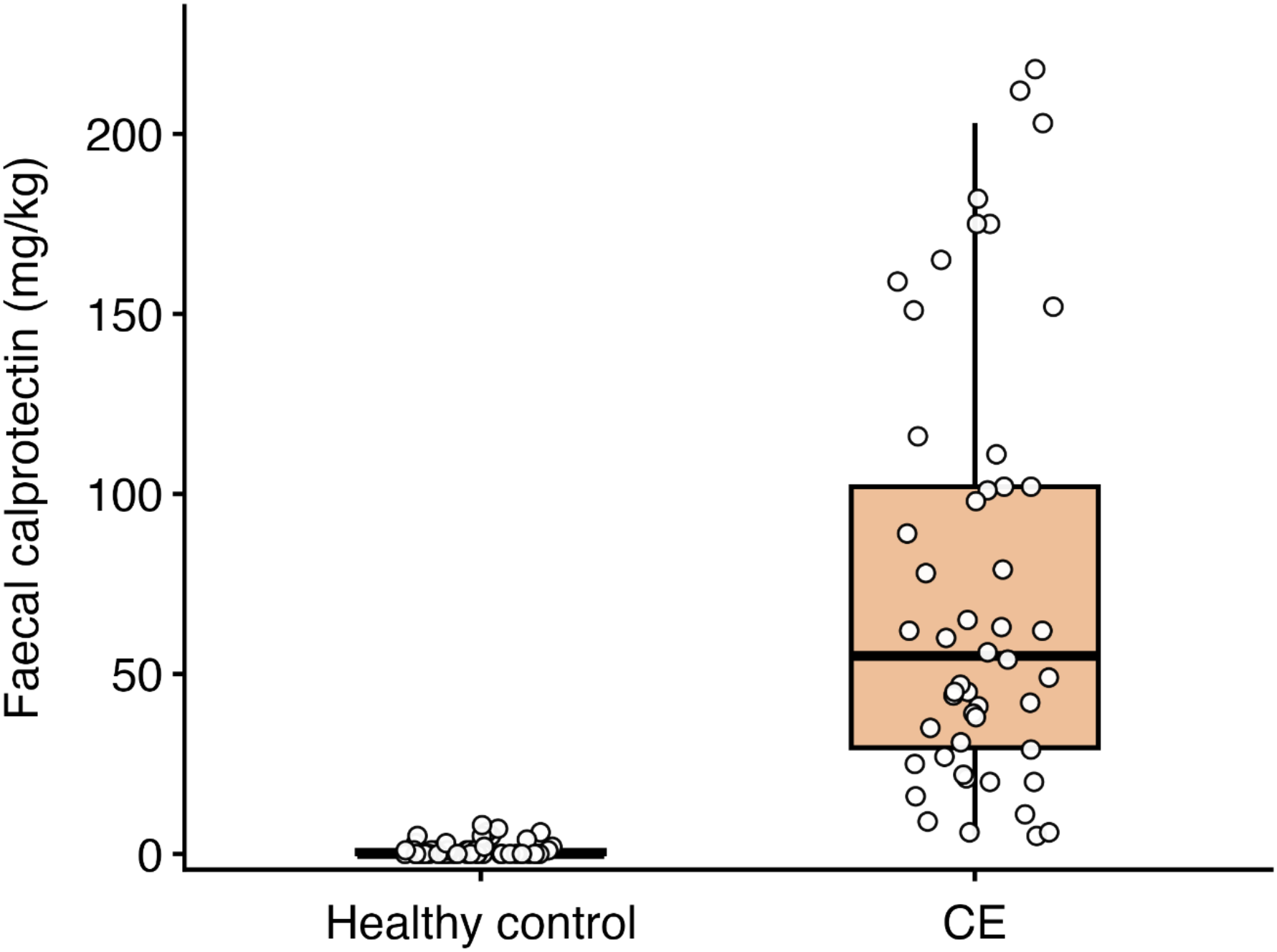
Box plot comparing faecal calprotectin concentrations measured by ELISA in healthy control cats (blue) and cats with clinically diagnosed chronic enteropathy (CE; orange).

**Table 3.** Summary of diagnostic performance metrics for three feline faecal calprotectin detection methods (LFT, Axxin reader, and ELISA), including AUC, sensitivity and specificity (with 95% confidence intervals), ROC-derived thresholds and Youden’s J. For the visual LFT, the ROC-derived cut-off of 1.5 corresponds to a score of ≥2, classified as clinically positive.

| **Marker** | **LFT** | **Axxin Reading** | **ELISA** |
|---|---|---|---|
| **AUC**<br>(95% CI) | **0.990**<br>(0.980-1.000) | **0.998**<br>(0.994-1.000) | **0.995**<br>(0.989-1.000) |
| **ROC-Derived Threshold** | **≥2** | **1181.5 (Area)** | **8.5 mg/kg** |
| **Sensitivity, %**<br>(95% CI) | **92**<br>(80.8-97.8) | **100**<br>(92.9-100) | **94**<br>(83.5-98.8) |
| **Specificity, %**<br>(95% CI) | **100**<br>(92.9-100) | **96**<br>(86.3-99.5) | **100**<br>(92.9-100) |
| **Youden’s J** | **0.92** | **0.96** | **0.94** |

### Adverse Events

No adverse events were reported in association with faecal sampling, LFT application, ELISA testing, or endoscopic biopsy.

## Discussion

This study demonstrated that a visually interpreted patient-side faecal calprotectin lateral flow assay showed high diagnostic discrimination between healthy dogs and dogs with histopathologically confirmed chronic inflammatory enteropathy (CIE), and between healthy cats and cats with clinically diagnosed chronic enteropathy (CE). Its diagnostic performance was similar to that of quantitative Axxin reader analysis and laboratory-based ELISA measurement within the study population (Tables 2 and 3). Findings from the additional canine cohorts demonstrate that LFT scores may vary across different gastrointestinal conditions and following clinical interventions, supporting further investigation of applications beyond CIE and CE discrimination.

Visual interpretation of the LFT showed similarly high diagnostic discrimination to quantitative Axxin reader analysis. In dogs, the AUC estimates were nearly identical, and a strong correlation was observed between visual scores and raw Axxin reader signals. These findings are particularly relevant because the Axxin reader provides an instrument-based interpretation of the same LFT, rather than representing a separate assay. Although the selected thresholds resulted in small differences in sensitivity and specificity, both approaches demonstrated high overall discrimination between CIE and healthy control groups. A similarly strong relationship was observed in cats. In dogs, thresholds of ≥2 and ≥3 produced different balances of sensitivity and specificity. A threshold of ≥2 maximised sensitivity (100%) but had lower specificity (90%), whereas a threshold of ≥3 increased specificity to 96%, with a corresponding reduction in sensitivity to 94%. Within the clinical interpretation of the assay, a score of 2 is classified as borderline rather than negative, while scores ≥3 are considered positive. This retains clinical visibility of dogs at the threshold associated with maximal sensitivity, while the positive category of ≥3 provides greater specificity. The Axxin reader achieved 96% sensitivity and 96% specificity. The relative importance of these measures will depend on the intended clinical application and the consequences of false-positive and false-negative results. These results indicate that visual assessment using the reference scale retained much of the diagnostic information obtained through instrument-based analysis within this study population. The ability to interpret the assay without a dedicated reader may reduce equipment requirements and support its use in clinical settings where instrument-based analysis is unavailable or impractical.

The visual LFT also demonstrated similarly high diagnostic discrimination to laboratory-based ELISA measurement within the study population. In dogs, the two methods produced almost identical AUC estimates and the same estimated sensitivity at their selected thresholds, with a small numerical difference in specificity. A strong correlation was observed between visual LFT scores and ELISA-measured concentrations. Similarly high discrimination was also observed in cats, although the selected feline thresholds produced different balances of sensitivity and specificity across the three methods. These findings are encouraging because they suggest that visual interpretation of a rapid patient-side assay can achieve similarly high discrimination between healthy and affected animals to laboratory-based measurement, without requiring the same analytical methodology. The potential value of the LFT therefore lies not in demonstrating analytical superiority to ELISA, but in providing high discrimination between the groups studied in a format suitable for patient-side use.

The feline findings extend the potential application of the LFT to cats with chronic enteropathy. Visual LFT interpretation demonstrated high discrimination between clinically affected cats and healthy controls, with 92% sensitivity and 100% specificity at the selected threshold. This is notable because the assay incorporates antibodies raised against recombinant canine calprotectin and previous research has demonstrated that an immunoassay developed for canine calprotectin can be used to quantify calprotectin in feline specimens (14). Previous work has also reported increased faecal calprotectin concentrations in cats with chronic enteropathy and other gastrointestinal disorders (13). Nevertheless, the feline cohort in the present study was defined using clinical criteria rather than histopathological confirmation, and the feline evidence base remains less extensive than that in dogs. The high specificity observed against healthy controls should not therefore be interpreted as an ability to distinguish inflammatory enteropathy from other gastrointestinal disorders. Further prospective studies in cats, including assessment during treatment and across different underlying causes of chronic enteropathy, are warranted.

Beyond the methodological comparisons, the findings in the additional canine cohorts provide insight into the biological and potential clinical interpretation of an increased faecal calprotectin result. All dogs with intestinal carcinoma had LFT scores ≥2, corresponding to borderline or positive results within the clinical interpretation of the assay, and their visual scores overlapped substantially with those of dogs with CIE (Figure 4). This reinforces that faecal calprotectin should be interpreted as a marker associated with intestinal inflammatory processes or mucosal injury, rather than as a disease-specific marker for CIE. In clinical practice, an increased result would therefore need to be interpreted alongside the animal’s history, examination findings and wider diagnostic assessment. Importantly, the present study was not designed to evaluate the LFT for detecting or excluding intestinal neoplasia. Its performance in distinguishing among different gastrointestinal diseases remains unknown.

The increase in LFT scores observed in a subset of dogs following NSAID administration is consistent with the possibility that faecal calprotectin responds to changes in intestinal inflammatory activity or mucosal injury associated with NSAID exposure (17). Scores increased in 13 of 20 dogs after 14 days of treatment, although the direction and magnitude of change varied between individuals (Figure 5). In contrast, Enderle, Köller and Heilmann (18) found no statistically significant overall change in faecal calprotectin concentrations in 14 dogs receiving NSAIDs, indicating that findings may vary between study populations, treatment protocols or assay methodologies. Whilst responses were not observed uniformly across all individuals, the findings suggest that further investigation of the LFT in dogs receiving NSAIDs is warranted. However, the absence of an untreated comparison group and independent measures of gastrointestinal injury means that the observed changes cannot be attributed conclusively to NSAID-induced intestinal damage. Further studies incorporating concurrent clinical, endoscopic or histopathological assessment would help define the relationship between changes in faecal calprotectin and NSAID-associated intestinal injury.

The reduction in LFT scores following dietary management of FRE provides preliminary evidence for the potential utility of the assay for longitudinal assessment during dietary intervention. All dogs had positive LFT results at baseline, and all demonstrated a reduction in LFT score following 12 weeks of dietary intervention (Figure 6). Following dietary intervention, eight of the 20 dogs had scores below the borderline range, while a further seven had a borderline score of 2. This consistent reduction across all 20 dogs is particularly encouraging and suggests that visual LFT scoring may provide a practical means of tracking changes over the course of dietary management. Previous research has identified associations between faecal calprotectin and clinical disease activity in dogs with CIE (11), while reductions in faecal calprotectin following treatment have been reported in cats with CE (12). Together, these findings support further investigation of faecal calprotectin as an adjunct to the clinical assessment of treatment response. A patient-side assay could be particularly useful for serial assessment because repeated measurements may demonstrate changes in faecal calprotectin-associated signals that are not apparent from a single time point. Although all included dogs were classified as clinical responders, the study did not assess whether the magnitude of reduction in LFT score correlated with the magnitude of clinical improvement or with remission defined using a validated clinical activity index. The consistent changes observed provide a strong rationale for prospective studies comparing changes in LFT score with validated clinical activity indices and other measures of treatment response.

While ELISA remains a valuable laboratory methodology, practical considerations may also influence the clinical utility of faecal calprotectin testing. Patient-side testing avoids laboratory sample submission and may therefore facilitate more immediate consideration of faecal calprotectin results in clinical practice. This may be particularly relevant in first-opinion practice, where access to specialist testing can be limited. The simplicity of repeat testing may also facilitate longitudinal assessment and monitoring of treatment response. This could be particularly valuable during dietary management, allowing clinicians to follow changes in LFT scores alongside clinical assessment over time.

Several limitations should be considered when interpreting these results. The case-control design, with clearly defined healthy and affected groups, may not fully reflect the diversity of patients encountered in routine clinical practice, where animals with other gastrointestinal and non-gastrointestinal conditions may also be tested. The statistically derived thresholds were selected post hoc using the same populations in which diagnostic performance was assessed and therefore require independent validation. The carcinoma, NSAID and FRE cohorts were exploratory in nature and included relatively small numbers of dogs, while feline CE was defined using clinical criteria rather than histopathological confirmation. Although this approach is consistent with the clinical definition of feline CE (16), the absence of histopathology means that inflammatory and neoplastic enteropathies could not be reliably distinguished within this cohort. The FRE cohort comprised only dogs that demonstrated a positive clinical response to dietary intervention and therefore represents a responder-enriched population. These findings cannot determine whether baseline or serial LFT measurements predict dietary response in an unselected chronic enteropathy population. The NSAID and dietary interventions were not standardised across all animals, which may have contributed to variability in LFT responses.

However, treatment reflected routine clinical management rather than a standardised study intervention, which may increase the relevance of these exploratory findings to real-world clinical settings while reducing experimental control. Inter-reader and intra-reader agreement for visual LFT scoring were not assessed and should be evaluated in future studies involving clinicians with different levels of experience.

Further studies in broader first-opinion populations and longitudinal treatment cohorts would help refine the role of faecal calprotectin testing within clinical diagnostic and monitoring pathways.

## Conclusion

In conclusion, the GIQuest® lateral flow assay demonstrated high diagnostic discrimination between healthy controls and dogs with histopathologically confirmed CIE or cats with clinically diagnosed CE, with visual interpretation providing similarly high discrimination to quantitative reader analysis and laboratory-based ELISA within the study cohorts. The findings highlight the potential clinical value of a rapid, visually interpreted patient-side assay that does not require dedicated reading equipment or laboratory analysis. Particularly encouraging were the consistent reductions in LFT scores observed across all clinically responsive dogs with FRE included in this exploratory cohort, supporting further investigation of the assay for longitudinal assessment alongside dietary management. Changes observed following NSAID administration further support investigation of the assay’s responsiveness to changes in intestinal inflammatory activity or mucosal injury. These findings support further prospective evaluation of the assay in the initial assessment and longitudinal monitoring of animals with chronic gastrointestinal disease.

## Author Contributions

**TC:** Methodology, Investigation, Writing – Original Draft, Writing – Review & Editing.

**HH:** Investigation, Formal Analysis, Writing – Original Draft, Writing – Review & Editing.

**CM:** Investigation, Writing – Original Draft, Writing – Review & Editing.

**LW:** Writing – Original Draft, Writing – Review & Editing.

**RO:** Conceptualisation, Methodology.

## Acknowledgments

The authors thank the veterinarians and owners who contributed samples towards this study.

## Data Availability Statement

The datasets generated and/or analysed during the current study are available from the corresponding author on reasonable request.

